# Extensive Practice Consolidates Sequential Movements into a Durable and Inflexible Motor Routine

**DOI:** 10.64898/2026.12.13.773742

**Authors:** Nathalie Picard, Machiko Ohbayashi

## Abstract

Extensive practice consolidates skilled movements into stable motor routines, yet whether increasing stability comes at the expense of behavioral flexibility remains unclear in nonhuman primates. Although sequential motor learning has been extensively studied in nonhuman primates, the long-term durability and flexibility of habit-like motor behavior remain largely unexplored. We followed two rhesus monkeys as they practiced the same 12-element reaching sequence for 5.75 and 3.34 years. Visually guided movements became increasingly predictive, and consecutive predictive responses gradually formed longer movement chunks. By approximately 300 training sessions, more than 90% of correct responses were predictive. Skilled performance persisted after training interruptions lasting 7 weeks in both monkeys and 20 weeks in one. After 34 or 60 months of practice, we modified the sequence by exchanging two target identities, altering movement amplitude while preserving direction and introducing only four new transitions. Both monkeys showed marked increases in response time, reduced predictive performance, and loss of long movement chunks. One monkey continued producing inappropriate predictive movements drawn from the familiar sequence, whereas the other shifted toward visually guided performance. Remarkably, reinstating the original sequence rapidly restored predictive performance and long movement chunks in both monkeys. These findings demonstrate that extensively practiced motor routines can remain highly stable over time and resist reorganization when task demands change. Their rapid reinstatement suggests that the original motor memory persists despite unsuccessful adaptation, revealing fundamental properties of habit-like motor behavior in nonhuman primates.

**Significance Statement:** Extensive practice can transform skilled movements into stable motor routines, yet whether increasing stability comes at the expense of behavioral flexibility remains unclear in nonhuman primates. We followed two monkeys performing a 12-element reaching sequence over several years. With practice, movements became increasingly predictive and were organized into long chunks. Skilled performance persisted after prolonged interruptions in training, but a small modification of the familiar sequence severely disrupted predictive performance and eliminated long movement chunks. Neither monkey regained stable predictive execution of the modified sequence. Remarkably, restoring the original sequence rapidly reinstated proficient performance. These findings demonstrate that extensively practiced motor routines acquire a durable and robust representation, revealing important habit-like properties of skilled movements in nonhuman primates.

## Introduction

With extensive practice, skilled movements become faster, more automatic, and increasingly stereotyped. Although motor skills and habits share features such as automaticity and stereotypy, they are distinct forms of learned behavior that have largely been studied separately. Their behavioral and neural mechanisms have been extensively investigated in rodents (Graybiel, 2008). In contrast, although skilled sequential movements have been widely studied in humans and nonhuman primates (NHPs), relatively little is known about how motor routines develop over years of practice, particularly their long-term stability and behavioral flexibility. An important unresolved question is whether extensively practiced motor skills acquire habit-like properties.

Habitual behaviors are acquired by repetition, expressed automatically or unconsciously, and are triggered by stimuli or context (Yin and Knowlton, 2006; Wood and Neal, 2007; Graybiel, 2008; Dolan and Dayan, 2013). Importantly, habits are durable as well as inflexible or resistant to change. Antecedent stimuli, rather than action outcome, provide the drive for habitual behaviors. For this reason, habits persist despite changes in the immediate outcome of the habitual behavior. For example, habits are relatively insensitive to reward devaluation as well as changes in the consistency of the action-outcome contingency, two aspects that have been well documented in rodents (Dickinson, 1985; Balleine and Dickinson, 1998; Yin and Knowlton, 2006; Graybiel, 2008) but not in monkeys.

Action chunking, in which individual movements are grouped into larger functional units, has been proposed as an important mechanism of habit formation (Dezfouli and Balleine, 2012; Smith and Graybiel, 2014). Although movement chunking has been observed in monkeys performing sequential movements (Rand et al., 2000; Levesque et al., 2007; Tremblay et al., 2009), many studies have used relatively short sequences or discontinuous execution, limiting analysis of how chunks develop over time. More importantly, little is known about whether motor sequences practiced for years remain stable after prolonged training interruptions, can be flexibly reorganized when task demands change, or remain intact after attempts to learn a new sequence. These questions are particularly relevant to understanding motor habits, in which the stability of established behavioral routines may come at the expense of flexibility.

In nonhuman primates, extensive research has characterized the acquisition, retention and neural control of skilled movement sequences. Monkeys can acquire highly skilled, internally generated sequences of reaching movements through prolonged practice (Matsuzaka et al., 2007; Picard et al., 2013; Ohbayashi et al., 2016; Ohbayashi, 2020). In addition, monkeys can develop stereotyped, self-generated patterned movements, suggesting that primates can acquire habit-like sequential behaviors (Desrochers et al., 2010). The cortical motor areas and basal ganglia have been extensively implicated in the acquisition and execution of sequential movements (e.g., Miyachi et al., 1997, 2002; Clower and Alexander, 1998; Nakamura et al., 1998, 1999; Matsumoto et al., 1999; Tanji, 2001; Hatsopoulos et al., 2003; Lee and Quessy, 2003; Ohbayashi et al., 2003; Ben-Shaul et al., 2004; Matsuzaka et al., 2007; Deffains et al., 2010; Picard et al., 2013; Ohbayashi et al., 2016; Ohbayashi, 2020; Ohbayashi and Picard, 2026).

Here, we examined the development of movement chunking, long-term retention, and behavioral flexibility in two macaque monkeys trained on the same 12-element reaching sequence for 5.75 years (Monkey WI) and 3.34 years (Monkey LA). We investigated how extensive practice shaped representations of sequential movements, whether acquired performance persisted after prolonged training interruptions, and how monkeys responded when the familiar sequence was modified and reinstated. We found that extensive practice produced highly stable motor routines that persisted without training and were remarkably resistant to modification. Importantly, restoring the original sequence rapidly reinstated proficient performance, suggesting that the familiar motor routine remained a robust representation despite prolonged exposure to the modified sequence. These findings reveal the durability and inflexibility of extensively practiced motor routines and provide a behavioral framework for investigating the formation and flexibility of motor habits in nonhuman primates.

## Materials and Methods

### Animals and behavioral task

We trained two rhesus monkeys (*Macaca mulatta*, 8–15 kg) to perform a sequential reaching task. The monkeys sat in a primate chair with the left arm comfortably restrained on an armrest. A stainless steel tube mounted at mouth level delivered controlled amounts of liquid reward. All animal care and experimental procedures complied with the NIH *Guide for the Care and Use of Laboratory Animals*, the *US Public Health Service Policy on Humane Care and Use of Laboratory Animals*, and institutional guidelines. All procedures were approved by the appropriate institutional committees (IACUC protocols #0303543, #0603511, #0903311, and #12020192).

The monkeys faced a touch-sensitive monitor displaying the outlines of five square targets arranged horizontally and numbered 1–5 from left to right (see Matsuzaka et al., 2007; Picard et al., 2013; Ohbayashi and Picard, 2020 for details). On each trial, one of the targets was filled with yellow, and the monkey was required to touch it with the right hand. Targets were presented in a fixed 12-element sequence (3–5–4–2–3–1–5–2– 4–5–1–4) that repeated continuously. A correct response was signaled by a 1-kHz tone, and the next target appeared 300 ms after the preceding correct response. Touches outside the designated target or failure to respond within 800 ms of target presentation were scored as errors. Incorrect responses were signaled by a 200-Hz tone, and the same sequence element was immediately repeated. A drop of water was delivered after a variable number of correct responses, typically ranging from 4 to 10.

Importantly, the task permitted anticipatory responses during the 300-ms delay before the next target appeared. If the monkey correctly touched the next target before its visual presentation, the task advanced to the following sequence element without displaying the anticipated target. Thus, with practice, the monkeys could perform the entire sequence continuously without visual guidance. During a typical training session, monkeys LA and WI performed more than 2,000 and 3,000 correct responses, respectively, in the repeating sequence.

### Training procedures

Both monkeys practiced the same 12-element sequence over several years. Monkey LA was initially trained to reach to pseudo-randomly selected targets (i.e., a random mode), which appeared 100 ms after the preceding touch, requiring visually guided responses. Monkey WI was trained on the repeating sequence from the beginning and was introduced to the random task several years later. When both task modes were used, blocks of randomly ordered targets alternated with blocks of the repeating sequence. The present study focuses exclusively on performance of the repeating sequence over 3.34 years (LA) and 5.75 years (WI) of training.

### Retention and sequence modification tests

To assess long-term retention, we examined sequence performance after interruptions in training lasting 7 weeks in both monkeys and an additional 20 weeks in monkey WI. To examine the flexibility of extensively practiced motor sequences, we modified the sequence after 34 months of training in monkey LA and 60 months in monkey WI. The modification involved exchanging target identities 1 and 2 in the original sequence, resulting in a new sequence (3–5–4–<u>1</u>–3–<u>2</u>–5–<u>1</u>–4–5–<u>2</u>–4). This manipulation altered the amplitude of eight movements while preserving their direction. The monkeys performed the modified sequence for 31 sessions (LA) and 22 sessions (WI), after which we reinstated the original sequence. To assess the effects of sequence modification and subsequent reinstatement, we compared response time (RT), the percentage of predictive responses, movement chunking, error rate (errors per correct response), and reward rate (rewards per second) across the pre-modification, modification, and reinstatement periods. We also examined movement-specific predictive performance across sessions to determine how individual movements were affected by the sequence modification.

### Behavioral measures

We used Response time (RT) as the primary measure of performance and defined RT as the interval between successive target touches minus the 300-ms delay preceding presentation of the next target. Thus, negative RT values indicated that the monkey touched the next target before it appeared. We included only correct responses in RT analyses.

We quantified Predictive performance as the percentage of correct responses with RT ≤ 150 ms. We assessed movement chunking by identifying consecutive predictive responses. We defined a movement chunk as a series of at least two consecutive predictive responses, and chunk length as the number of responses within that series. To quantify the extent of continuous predictive performance, we calculated the percentage of predictive responses belonging to chunks of 12 or more consecutive responses (% chunk12+). Because the 12-element sequence repeated continuously, high values of % chunk12+ indicated that the monkeys performed the entire sequence cycles predictively without relying on visual guidance for each movement.

To assess behavioral performance during sequence modification and subsequent reinstatement of the original sequence, we also calculated error rate, defined as the number of errors per correct response, and reward rate, defined as the number of rewards delivered per second. In addition, we calculated movement-specific predictive performance as the percentage of correct responses classified as predictive for each of the 12 movements in the sequence. These measures allowed us to assess changes in overall performance and to determine whether sequence modification affected individual movements differently. We report data as mean ± standard deviation (SD).

## Results

### Predictive performance and movement chunking develop gradually with practice

Learning of the repeating sequence was characterized by a progressive reduction in response time (RT) and a corresponding increase in the percentage of predictive responses (RT ≤ 150 ms) (Fig. 1A). In monkey WI, median RT decreased from 700 ms in the initial training session and gradually approached a plateau after approximately 300 sessions, averaging −48 ± 16.5 ms thereafter. Monkey LA began with a shorter RT of 340 ms, likely because it had previously been trained to reach to randomly presented targets. Nevertheless, the time course of RT reduction was similar in both monkeys, with RT averaging −65 ± 8.8 ms in LA after the 300th session. The decline in RT was well described by the power law of practice (WI: R² = 0.91; LA: R² = 0.90) (Newell and Rosenbloom, 1981). The percentage of predictive responses increased in parallel with the decline in RT, exceeding 90% of correct responses in both monkeys by approximately the 300th training session.

**Figure 1.**
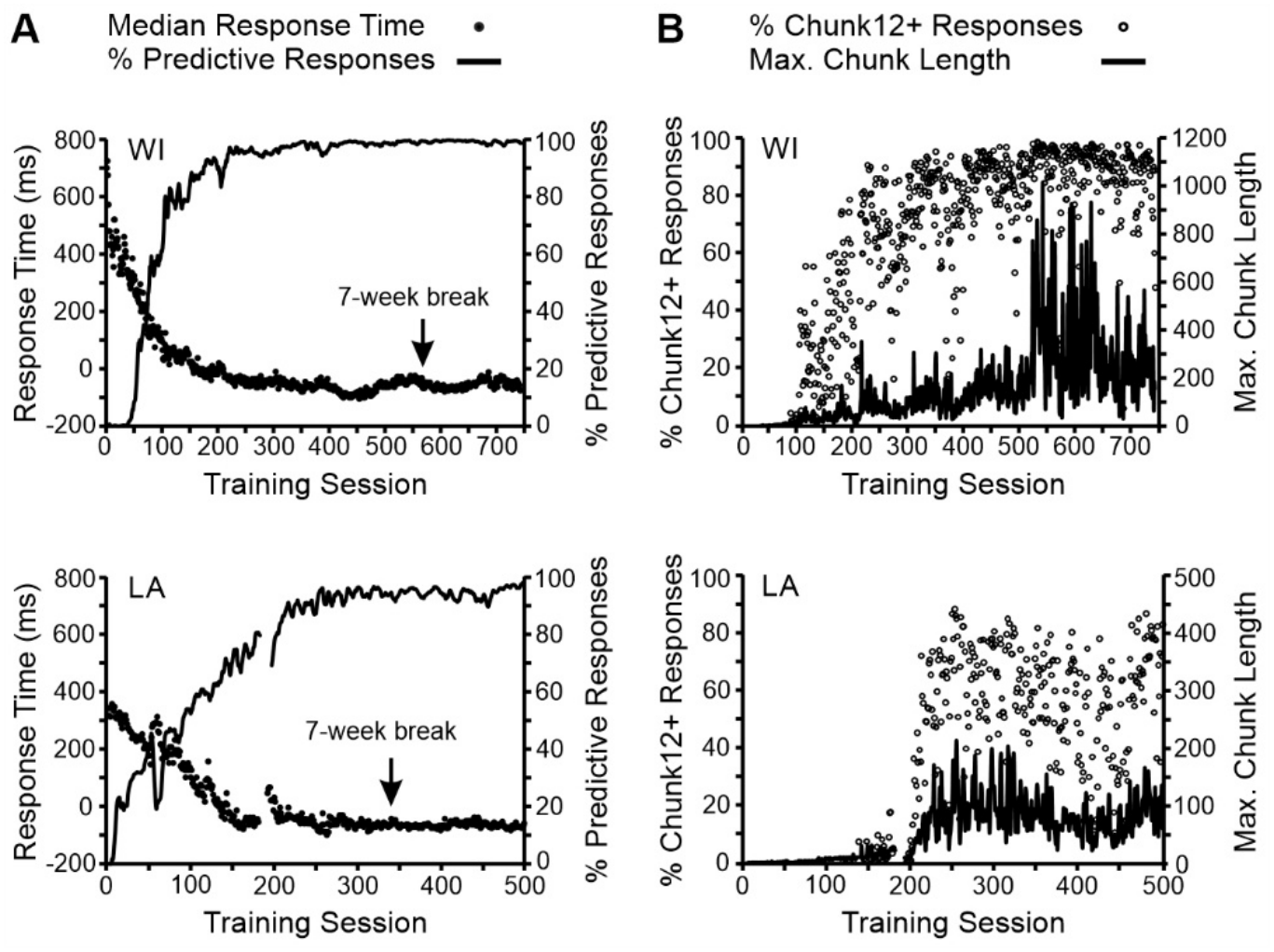
Performance improvement during extended practice. **A**, Changes in median response time (RT; filled circles, left axis) and percentage of predictive responses (solid line, right axis) across training sessions. Predictive responses were defined as correct responses with RT ≤ 150 ms. Each data point represents performance during an entire training session, typically comprising thousands of responses. The two transient increases in RT and corresponding decreases in predictive performance in monkey LA (sessions 54 and 183) coincided with changes in the reward schedule. Arrows indicate 7-week interruptions in training. **B**, Development of movement chunking across training sessions. A movement chunk was defined as a series of at least two consecutive predictive responses. Maximum chunk length (solid line, right axis) represents the longest series of consecutive predictive responses within a training session. The percentage of chunk12+ responses (open circles, left axis) represents the proportion of predictive responses belonging to chunks of 12 or more consecutive movements. Chunking measures showed substantial session-to-session variability even after median RT had stabilized. Data are shown for monkey WI (top) and monkey LA (bottom).

In parallel with these improvements, the monkeys gradually developed the ability to perform increasingly long series of consecutive predictive responses, which we defined as movement chunks (Fig. 1B). A chunk consisted of at least two consecutive predictive responses, and its length was defined by the number of responses in the series. Early in training, predictive responses were mostly isolated, but with practice, the monkeys began to produce multiple predictive responses consecutively, forming progressively longer chunks. The movements that first became predictive and the patterns of chunk formation differed between the two monkeys. Chunks spanning the entire 12-element sequence first emerged after 77 training sessions in WI and 131 sessions in LA. Thus, although both monkeys learned the same sequence, movement chunks developed along different trajectories, suggesting that their formation was not determined solely by the structure of the sequence.

Movement chunks did not simply become longer with practice. Instead, their composition changed repeatedly during learning, with some chunks disappearing and others emerging or combining into longer sequences (Fig. 2). For example, in monkey WI, movement 1–4 initially dominated predictive performance, accounting for 82% of all predictive responses in session 42. By session 60, this preference had declined, and new chunks, such as 3–1–5 and 3–5–4–2, had become prominent. By session 74, the monkey performed longer and more varied chunks, although some of these patterns were temporary. For example, the chunk 3–1–5–2–4–5 observed in WI (session 74) and the chunk 3–1–5–2 observed in LA (session 98) disappeared and did not reappear as part of longer predictive sequences until much later in training. In other cases, shorter chunks appeared to merge into longer ones, as illustrated by the chunk 1–4–3–5–4–2–3–1–5 in LA (session 131). Thus, chunk formation was a dynamic process involving the emergence, disappearance, and recombination of predictive movement sequences rather than a gradual extension of fixed movement patterns.

**Figure 2.**
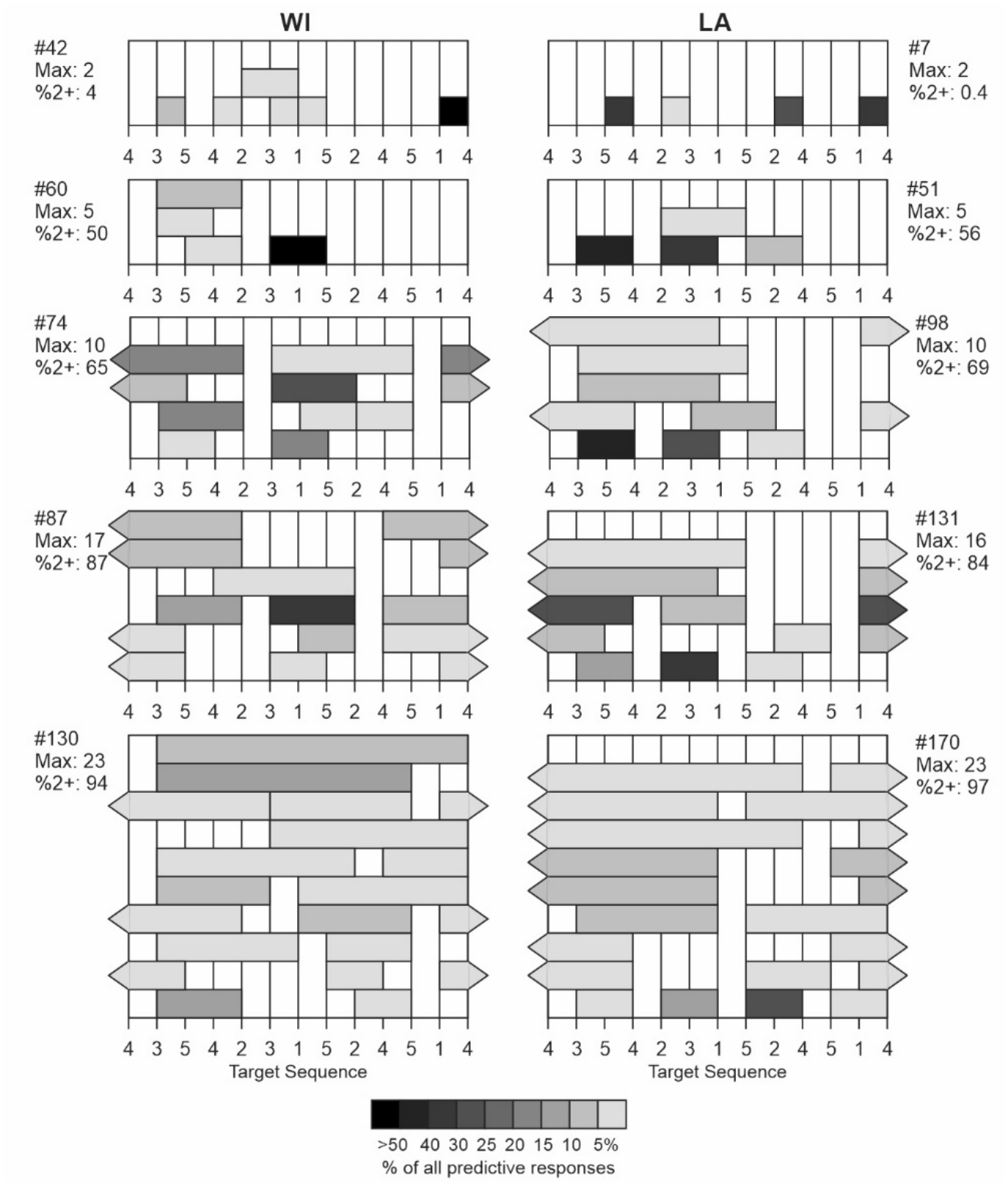
Evolution of movement chunking during sequence learning. Patterns of movement chunking at different stages of sequence learning in monkey WI (left) and monkey LA (right). The five pairs of plots show representative training sessions approximately matched for the stage of chunk development in the two monkeys. For each session, the session number (#), maximum chunk length (Max), and percentage of predictive responses belonging to chunks of two or more consecutive movements (%2+) are indicated. The top row shows the first session in which each monkey produced movement chunks of length two. Each plot illustrates the different patterns of consecutive predictive movements observed during a training session (vertical order is arbitrary). The target sequence is shown along the horizontal axis, and shaded intervals between targets indicate movements performed predictively. Consecutive predictive movements within a chunk are connected without intervening vertical dividing lines. Arrowheads to the left and right of the plots indicate chunk continuity between moves 1-4 and 4-3. Shading intensity represents the frequency of each chunk pattern, expressed as a percentage of all predictive responses in the session. Patterns accounting for less than 1% of predictive responses are not shown.

Importantly, the ability to execute the entire sequence predictively did not immediately lead to its consistent performance as a single continuous chunk. Even after full-sequence predictive performance first emerged, both monkeys continued to preferentially execute shorter chunks of approximately 3–7 movements (e.g., session 87 in WI and session 131 in LA; Fig. 2). Consistent execution of the entire sequence, quantified as the percentage of predictive responses belonging to chunks of 12 or more movements (% chunk12+), developed gradually over additional training sessions (Fig. 1B). Although this measure remained variable, it reached a relatively stable range after approximately 200 sessions (WI: 81 ± 15%; LA: 57 ± 19%). By this stage, the rate of RT improvement had also slowed substantially, indicating that performance was approaching a plateau (Fig. 1A). Thus, the formation of long, continuous movement chunks required prolonged practice beyond the initial emergence of predictive movements, consistent with the chunking theory of skill acquisition (Newell and Rosenbloom, 1981).

### Extensively practiced motor sequences persist after prolonged breaks in training

Sequence performance continued to stabilize with extended practice, even after RT and other behavioral measures had reached a plateau (Matsuzaka et al., 2007; Picard et al., 2013). To examine the long-term retention of the learned sequence, we assessed performance after prolonged interruptions in training (Fig. 3, Table 1). In monkey LA, a 7-week break after 20 months of training resulted in a slight decline in performance. In contrast, monkey WI showed no apparent disruption after a 7-week break following 36 months of training. Remarkably, after more than 4 years of practice, WI maintained a high level of sequence performance even after a 20-week interruption. Although measures of movement chunking showed some decline when training resumed (Fig. 1B), RT and the percentage of predictive responses remained largely unchanged, indicating that the monkey retained the ability to execute the sequence proficiently. Together, these observations demonstrate that extensively practiced motor sequences can remain highly stable over prolonged periods without practice, consistent with the development of durable motor routines.

**Figure 3.**
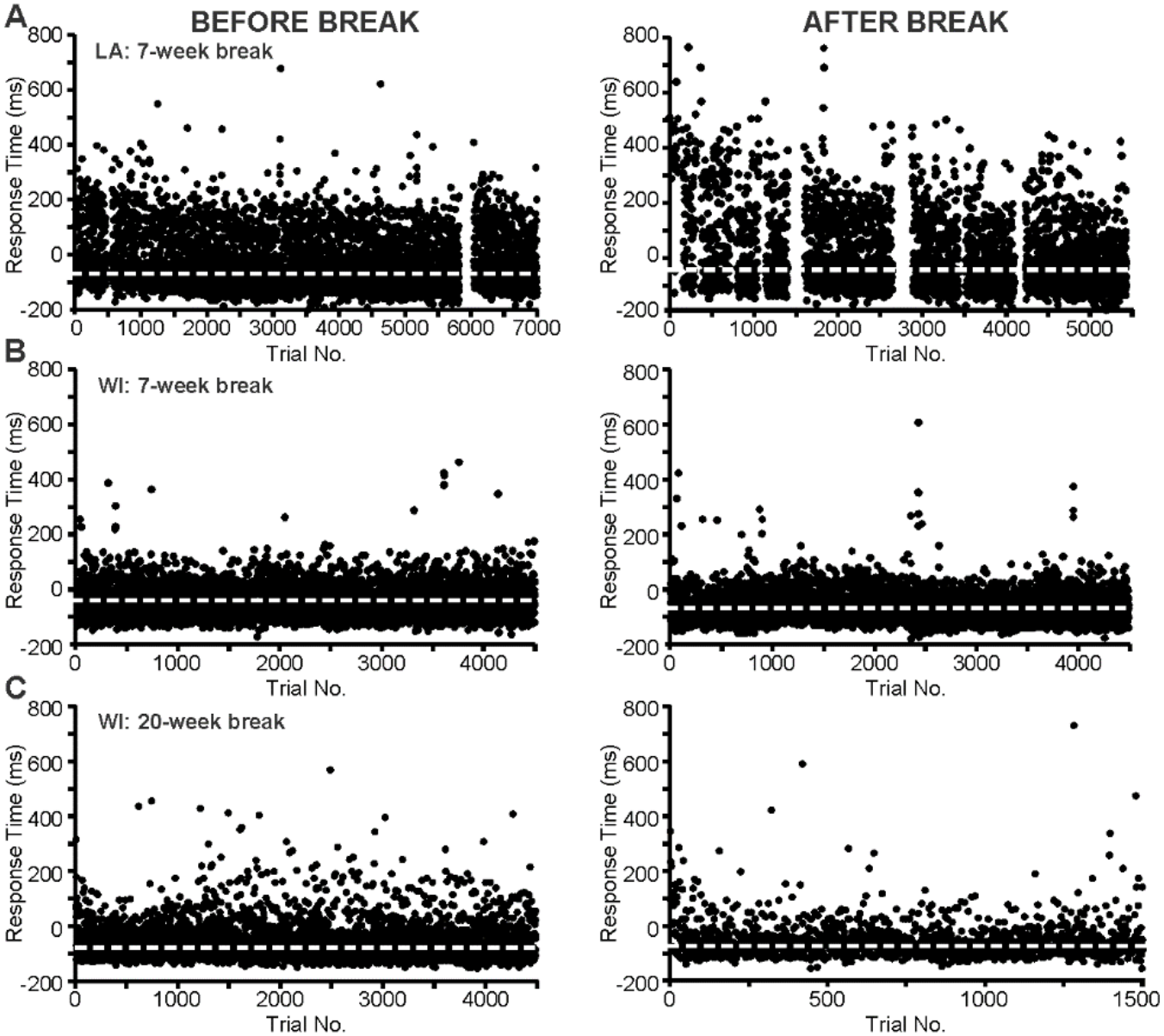
Long-term retention of extensively practiced sequential movements after prolonged interruptions in training. Response times (RTs) for individual correct movements during the training sessions immediately before (left) and after (right) prolonged interruptions in practice. Each dot represents the RT of a single correct response, and dashed horizontal lines indicate the median RT for each session. Gaps in the data represent pauses initiated by the monkeys. **A**, Monkey LA was tested after a 7-week interruption following 20 months of training (after session 338). RTs were initially longer when training resumed but returned toward prebreak levels by the end of the session. **B**, Monkey WI was tested after a 7-week interruption following 36 months of training (after session 566). RTs remained largely unchanged after the break, indicating strong retention of the practiced sequence. **C**, Monkey WI was tested after an additional 20-week interruption following more than 4 years of training (after session 743). RTs remained similar to prebreak values, demonstrating that proficient sequence performance was largely preserved despite the prolonged absence of practice.

**Table 1.** Summary statistics for long-term sequence retention.

|  | 7 weeks break, 36 months into training |  | 20 weeks break, > 4 years into training |  |
| Monkey WI | Before | After | Before | After |
|---|---|---|---|---|
| median RT (ms) | –40 | –68 | –76 | –68 |
| % Predictive | 100 | 100 | 98 | 98 |
| % Chunk12+ | 95 | 92 | 47 | 43 |
| Max. Chunk | 294 | 361 | 155 | 35 |
|  | 7 weeks break, 20 months into training |  |  |  |
| Monkey LA | Before | After |  |  |
| median RT (ms) | –68 | –44 |  |  |
| % Predictive | 94 | 86 |  |  |
| % Chunk12+ | 62 | 36 |  |  |
| Max. Chunk | 96 | 59 |  |  |

### Extensively practiced motor sequences resist modification

After the monkeys practiced the same 12-element sequence for 34 months (LA) and 60 months (WI), we examined whether the monkeys could adapt to a modification of the familiar sequence. The original sequence (4–3–5–4–2–3–1–5–2–4–5–1) was modified by exchanging targets 1 and 2, resulting in a new sequence (4–3–5–4–1–3–2– 5–1–4–5–2). This manipulation changed the amplitude, not the direction, of eight movements. It introduced four new movements (4–1, 1–3, 3–2, and 2–5), while the remaining eight movements were also present in the original sequence. Four movements retained their original positions in the sequence, including three consecutive movements (4–3–5–4). We refer to the altered sequence as the modified sequence and the period of exposure to it as the modified period.

The modified sequence was introduced in session #836 for WI, 92 sessions after the 20-week training interruption, and in session #509 for LA, 170 sessions after the 7-week interruption. The alteration severely degraded the animals’ performance on all moves of the sequence including the 4 unchanged ones (3 of them consecutive in the segment 4–3–5–4). The monkeys showed a pronounced decline in predictive performance, a substantial RT increase (Fig. 4A), and a total absence of chunking for all of the sessions in which they were exposed to the modified sequence (Fig. 4B). For WI, the error rate increased from 0.16 ± 0.05 errors per correct response during the 10 sessions preceding the modification to 1.2 ± 0.32 during the modified period (*t-test*, df = 30, t = −10.21, *p* = 2.8 × 10⁻¹¹; Fig. 4C). Errors occurred at comparable rates on modified and unchanged movements. The increase in RT and error rate together reduced the reward rate from 0.36 ± 0.04 to 0.25 ± 0.07 rewards/sec (*t-test*, df = 30, t = 4.48, *p* = 1.0 × 10⁻⁴). For comparison, monkey LA’s RT dropped by 30% and predictive responses increased to 31% in the same number of training sessions during initial sequence learning (Fig. 1A) (comparison for monkey WI is not possible because his initial improvement on the task was in part due to general learning). These observations indicate that the monkeys had considerable difficulty adapting their extensively practiced motor sequences to the new requirements.

**Figure 4.**
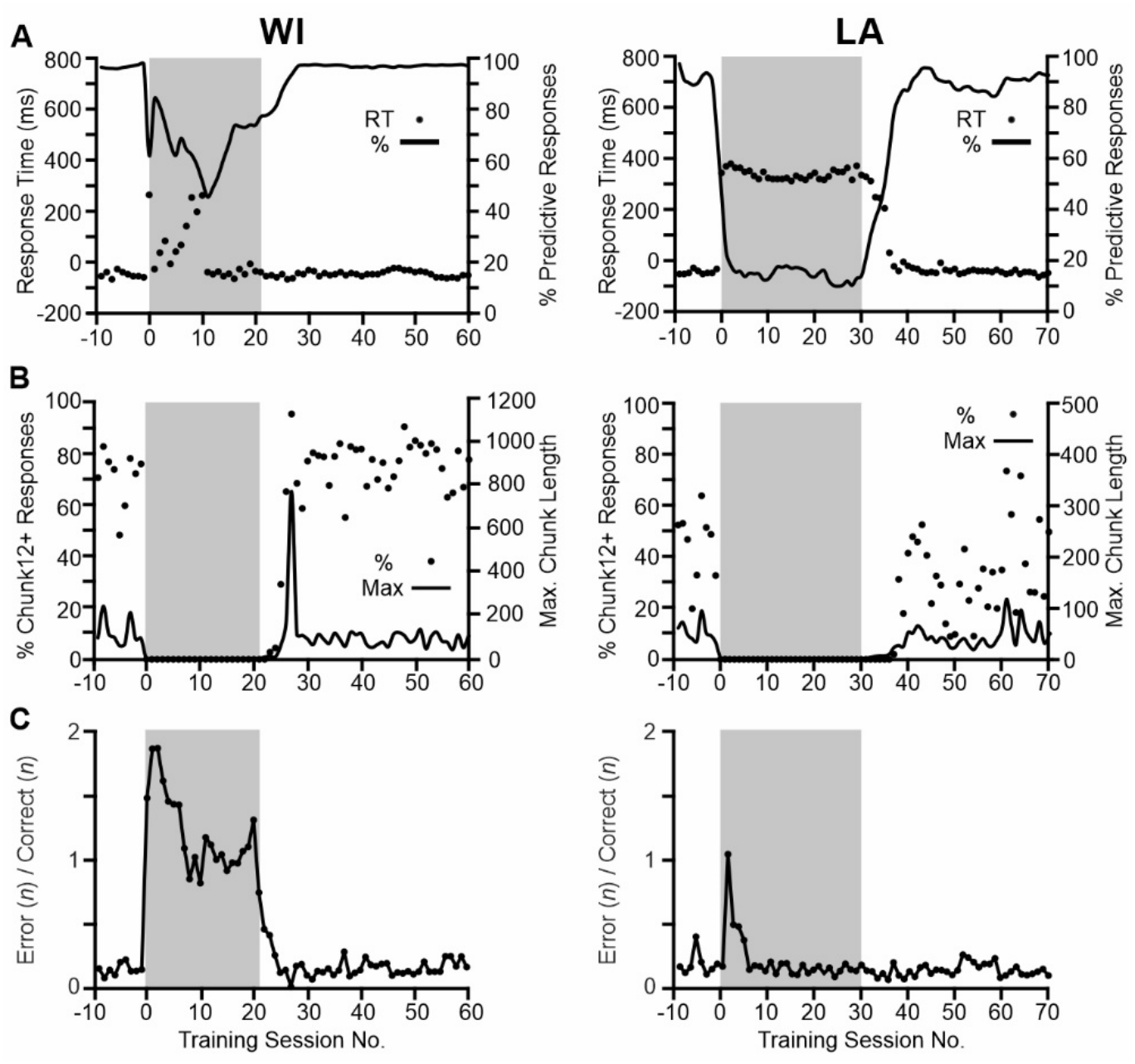
Sequence performance before, during, and after exposure to the modified sequence in monkey WI (left) and monkey LA (right). Shaded areas indicate the modified period (22 sessions for WI and 31 sessions for LA). Session 0 marks the introduction of the modified sequence. **A**, Median response time (RT; filled circles, left axis) and percentage of predictive responses (solid line, right axis). Sequence modification caused an immediate increase in RT and a sharp decline in predictive performance in both monkeys. Although performance partially improved during the modified period, neither monkey regained its previous level of proficiency. Both measures rapidly returned to pre-modification levels when the original sequence was reinstated. **B**, Percentage of predictive responses belonging to chunks of 12 or more consecutive movements (% chunk12+; filled circles, left axis) and maximum chunk length (solid line, right axis). Long movement chunks disappeared during the modified period in both monkeys but rapidly reemerged after reinstatement of the original sequence. Monkey WI showed a transient increase in maximum chunk length immediately after reinstatement. **C**, Error rate, expressed as the number of incorrect responses per correct response. Monkey WI showed a pronounced increase in errors during the modified period, whereas monkey LA showed only a transient increase, followed by relatively low error rates. In both monkeys, error rates returned to pre-modification levels immediately after reinstatement, without apparent after-effects associated with exposure to the modified sequence.

When monkey WI committed a prediction error (RT <= 150 ms), he most often drew from familiar sequence components (moves common to the original and modified sequence; 87% of prediction errors). WI rarely produced (as an error) one of the 4 new moves introduced with the modified sequence (3% of prediction errors). This contrasts with his behavior with the original sequence prior to the switch when prediction errors consisted of familiar moves 45% of the time and moves unique the modified sequence 19% of the time. Thus, WI’s production of familiar moves at the wrong place in the sequence was more pronounced for the modified sequence than for normal performance (*t-test*, df = 30, t = –12.3, *p* = 3.0 x 10–13). Conversely, WI’s errors were more exploratory in nature (out of the familiar range) during normal performance than for the modified sequence (*t-test*, df = 30, t = 7.89, *p* = 8.4 x 10–9). These observations show the persistence of the familiar sequence representation during the modified period, at the level of single components, and the difficulty of establishing new motor (response-response) associations for this monkey.

Monkey LA responded differently to the sequence modification. Its predictive performance declined from an average of 91% before the modification to 15% during the first three sessions with the modified sequence and remained low throughout the remaining modified period (14 ± 4%). LA predominantly relied on visual guidance. Consequently, its error rate remained largely unchanged, averaging 0.17 ± 0.09 errors per correct response before the modification and 0.19 ± 0.18 during the modified period (*t-test*, df = 43, t = −0.23, *p* = 0.82). Nevertheless, the increase in RT substantially reduced the reward rate from 0.54 ± 0.09 to 0.29 ± 0.04 rewards/s (*t-test*, df = 43, t = 13.31, *p* = 7.63 × 10⁻¹⁷). Thus, neither successfully adapted its highly practiced predictive performance to the new sequence. This difficulty contrasted with the initial acquisition of the original sequence.

### Speed improvement without stable acquisition of the modified sequence

Although WI initially showed a marked disruption in performance, its RT and percentage of predictive responses began to improve after approximately 11 sessions with the modified sequence (Fig. 4A). However, this improvement did not follow the gradual, consistent pattern observed during initial sequence learning. Instead, predictive performance fluctuated markedly across sessions, particularly for movements affected by the modification (Fig. 5).

**Figure 5.**
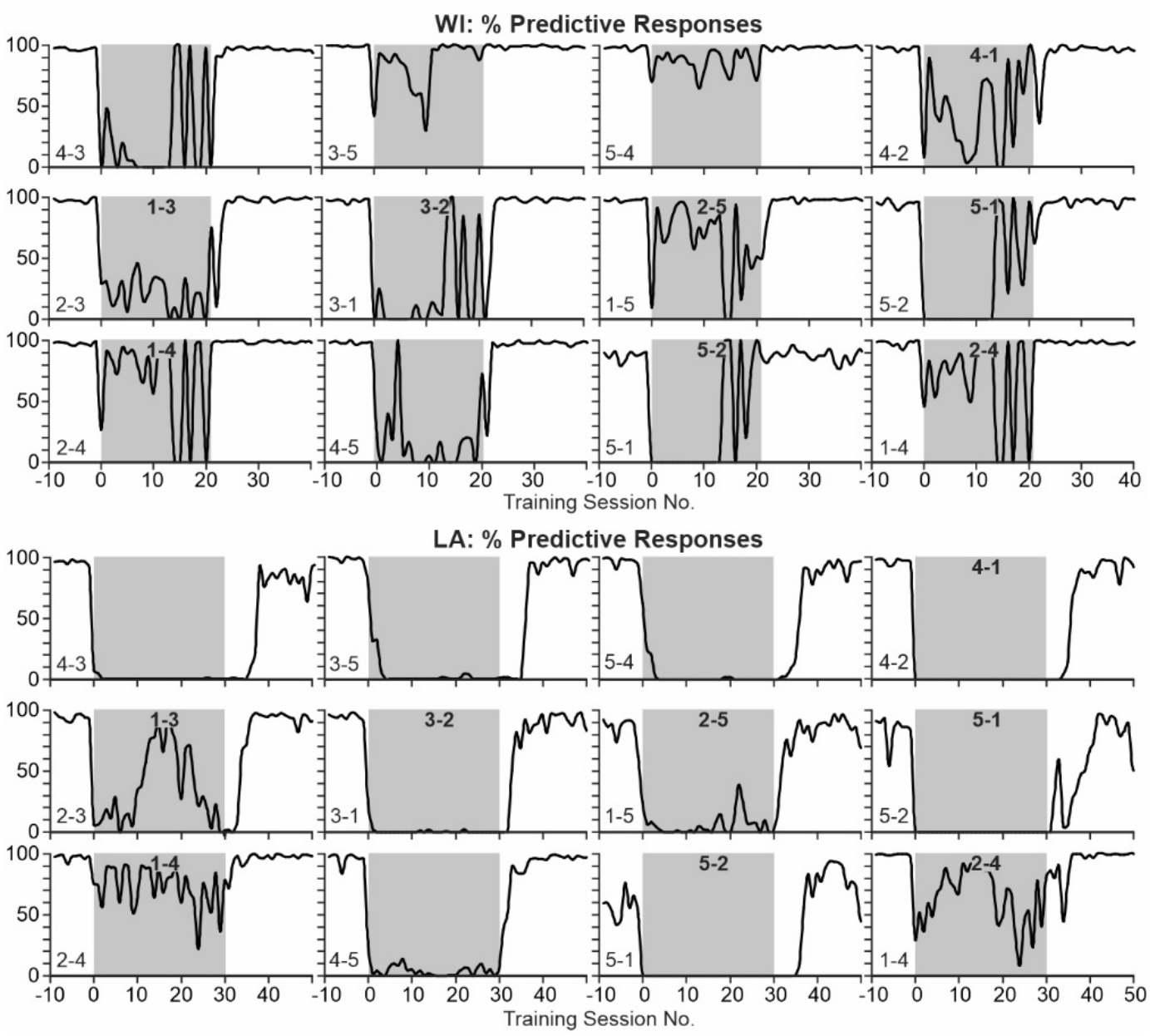
Sequence modification disrupts all component movements. Changes in the percentage of predictive responses for each of the 12 movements for monkey WI (top) and monkey LA (bottom). Movements are arranged in sequence order from left to right and top to bottom. Shaded areas indicate the period of exposure to the modified sequence (22 sessions for WI and 31 sessions for LA). Session 0 marks the introduction of the modified sequence. Movement identities in the original sequence are indicated at the bottom left of each plot. For movements that changed with sequence modification, the new movement identities are indicated in bold above the shaded area. Sequence modification disrupted predictive performance across the sequence in both monkeys, including movements that remained unchanged. Although WI showed partial recovery of overall response speed (Fig. 4A), predictive performance fluctuated markedly across sessions for several individual movements, without consistent improvement. In contrast, LA made few predictive responses during the modified period, with variable predictive performance restricted to a subset of movements. For both monkeys, predictive performance rapidly recovered across the sequence when the original sequence was reinstated.

Examination of movement-specific performance during the modified period revealed that some predictive performance for some movements fluctuated together across sessions, whereas others showed the opposite pattern (Fig. 5). To characterize these relationships, we examined pairwise correlations in predictive performance between all sequence movements across the last nine sessions of the modified period. This analysis revealed two groups of movements showing strong positive correlations within each group and negative correlations between groups. Group 1 consisted of movements 4–3, 3–2, 5–1, and 5–2 (*r* = 0.737–0.995, median = 0.864), whereas Group 2 consisted of movements 4–1, 2–5, 1–4, and 2–4 (*r* = 0.636–1.0, median = 0.766). Correlations between movements in the two groups were consistently negative (*r* = −1.0 to −0.484, median = −0.799). Thus, when predictive performance was high for one group, it tended to be low for the other, and this relationship reversed across sessions.

This alternating pattern differed markedly from the changes observed during initial learning of the original sequence (Fig. 6A). To quantify this difference, we calculated pairwise correlations between the percentages of predictive responses for individual movements across four successive epochs of initial learning and compared them with correlations during the final nine sessions of the modified period (Fig. 6B). During initial learning, correlations between movements were predominantly positive and became progressively stronger with practice (Fig. 6B, top). Across the four learning epochs, median negative correlations ranged from −0.182 to −0.084, whereas median positive correlations ranged from 0.384 to 0.532. In contrast, correlations during the modified period showed a distinctly bimodal distribution, with a median negative correlation of −0.629 and a median positive correlation of 0.616 (Fig. 6B, bottom).

**Figure 6.**
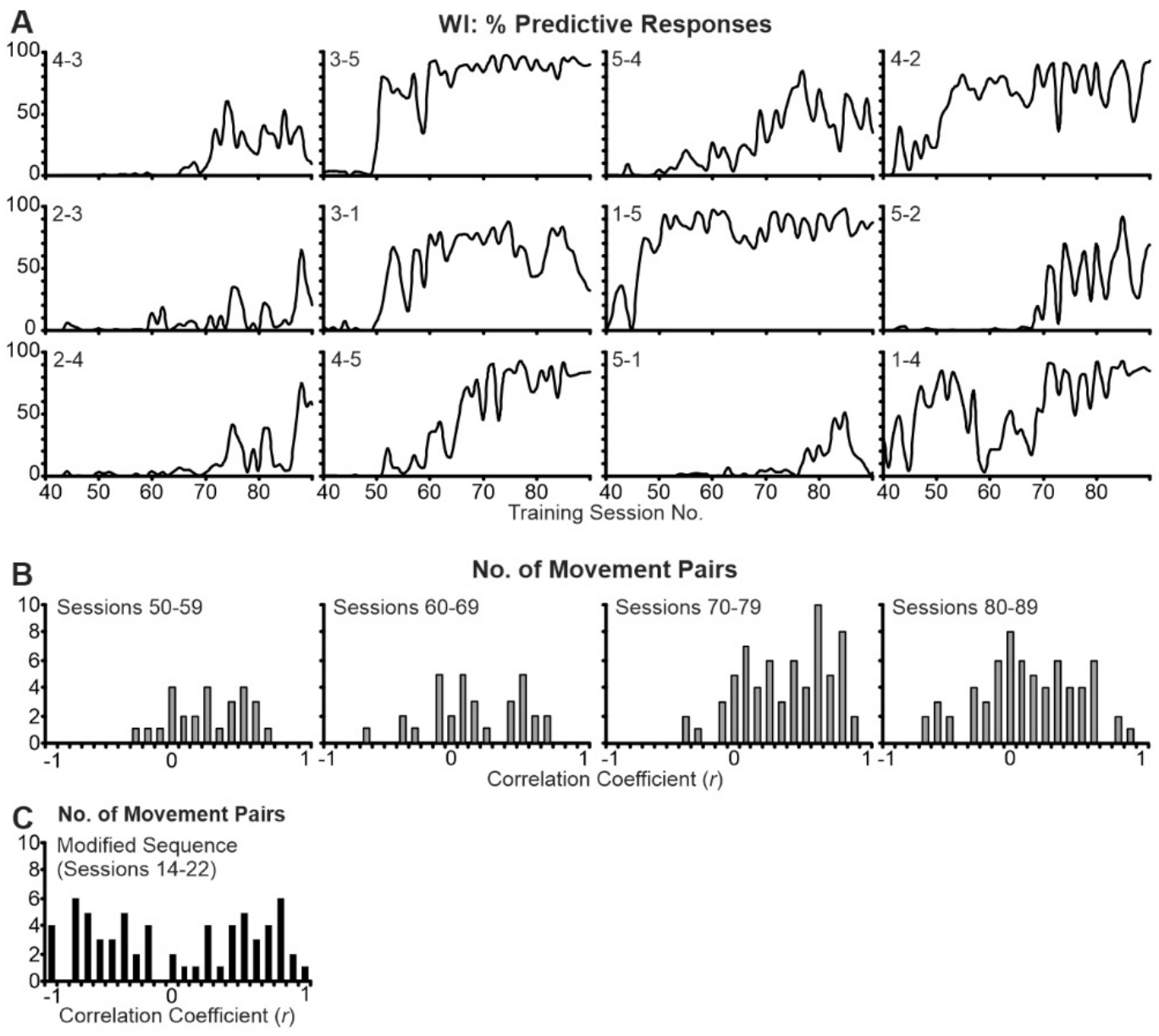
Movement-specific predictive performance shows different correlation patterns during initial learning and sequence modification. **A**, Changes in the percentage of predictive responses (RT ≤ 150 ms) for each of the 12 movements for monkey WI during early learning of the original sequence (sessions 40– 90). Movements are arranged in sequence order, as in Fig. 5. Although predictive performance varied across sessions, the pronounced, opposing fluctuations observed among movements during exposure to the modified sequence (Fig. 5) were not evident during initial learning. **B**, Distributions of pairwise correlation coefficients (*r*) between movement-specific percentages of predictive responses during initial learning. Correlations were calculated across four consecutive, blocks of 10 training sessions (sessions 50–59, 60–69, 70–79, and 80–89). Movements with fewer than 10% predictive responses within a block were excluded from the correlation analysis for that block. Positive correlations were more frequent than negative correlations in all four blocks (positive/negative pairs: 19/7, 20/11, 55/11, and 37/29, respectively). Median positive correlations were 0.458, 0.436, 0.532, and 0.384, whereas median negative correlations were −0.084, −0.159, −0.131, and −0.182, respectively. **C**, Distribution of correlation coefficients calculated across the final nine sessions of exposure to the modified sequence (sessions 14–22). In contrast to initial learning, the distribution showed prominent positive and negative correlations (median positive *r* = 0.616; median negative *r* = −0.629).

These findings indicate that WI could improve predictive performance for subsets of movements but failed to develop a stable, integrated pattern of predictive responses across the modified sequence. The absence of long movement chunks during the modified period further supports this interpretation (Fig. 4B). Rather than gradually acquiring a coherent new sequence, WI exhibited competing patterns of predictive performance involving both modified and unchanged movements, suggesting unstable reorganization of the sequence.

### Original sequence performance rapidly recovers after reinstatement

When the original sequence was reinstated, both monkeys rapidly recovered their previous levels of performance. The percentage of predictive responses returned to over 90%, RT decreased to pre-modification levels, and long movement chunks spanning the entire sequence reappeared (Fig. 4A, B). The error rate also returned immediately to the pre-modification level in WI and remained low in LA (Fig. 4C). For both monkeys, the average error rate during the first 10 sessions after reinstatement did not differ significantly from that during the 10 sessions preceding the modification (*t-test*, df = 18; WI: *p* = 0.44; LA: *p* = 0.19). Notably, performance recovered without apparent transient disruptions or aftereffects associated with exposure to the modified sequence. These findings indicate that the extensively practiced sequence was retained throughout the modified period and could be rapidly re-expressed when the original sequence was reinstated.

## Discussion

Our findings provide compelling behavioral evidence that years of extensive practice can establish motor routines with prominent habit-like properties in nonhuman primates. Both monkeys developed rapid, predictive execution of a 12-element reaching sequence, with movements organized into long, continuous chunks. This highly proficient performance persisted after 7-week interruptions in both monkeys and a 20-week interruption in one. However, exchanging two target identities severely disrupted predictive performance and chunking, and neither monkey regained its previous proficiency with the modified sequence. Remarkably, reinstating the original sequence rapidly restored performance. Together, these findings reveal a highly stable, integrated motor routine that was resistant to behavioral reorganization yet could be rapidly re-expressed when familiar task requirements were restored.

The prolonged acquisition period of the 12-element sequence allowed us to follow the organization of predictive movements into chunks, consistent with the view that habitual actions may comprise integrated action sequences (Dezfouli and Balleine, 2012; Smith and Graybiel, 2014). During approximately the first 200 sessions, chunks emerged, disappeared, and recombined rather than simply growing through the addition of successive movements. Their evolution differed between monkeys trained on the same sequence, suggesting that chunk organization depended partly on individual learning histories and not solely on sequence structure. The variable-ratio reinforcement schedule may have contributed to these fluctuations: coincidental associations between reward delivery and individual movements or short movement sequences could have influenced early chunk formation. This possibility could be tested by manipulating reward timing or probability.

The first predictive execution of the entire sequence did not immediately lead to its consistent performance as a continuous chunk. Shorter chunks remained prevalent for many additional sessions, while the proportion of predictive responses belonging to chunks spanning the full sequence increased gradually. By approximately 200–300 sessions, long chunks became a more stable feature of performance, RT approached a plateau, and predictive responses predominated. Thus, extensive practice improved not only movement speed but also the stability of sequential organization. This progression may contribute to the formation of durable, habit-like motor routines.

Long-term retention was evident after 7-week interruptions in both monkeys and a 20-week interruption in WI. These observations extend earlier findings that skilled sequential performance remains stable after prolonged practice (Matsuzaka et al., 2007; Picard et al., 2013). In contrast, a relatively modest change in the practiced sequence caused a marked disruption, even for those movements that were not modified. The disappearance of long chunks suggests that learned predictive performance depended on the organization of the sequence as a whole, rather than merely on proficiency with individual movement components (Rand et al., 1998, 2000).

WI’s behavior was particularly informative. During the modified period, its predictive errors disproportionately involved familiar movement components and persisted despite increased errors and reduced reward efficiency, suggesting interference from previously acquired movement associations. One possible interpretation is that extensive practice biased performance toward exploitation of familiar responses rather than exploration of alternative combinations. Although WI partially improved its RT and predictive performance, these improvements were inconsistent across movements and sessions. Strong negative correlations between subsets of movements contrasted with the predominantly positive correlations observed during initial learning. Thus, WI showed improvement in individual movements but failed to develop a stable, coherent predictive pattern for the modified sequence.

The contrasting responses of the two monkeys to sequence modification suggest different modes of control when a highly practiced motor routine is no longer appropriate. WI continued to generate familiar predictive movements, including responses at inappropriate sequence positions, despite increased errors and reduced reward efficiency. In contrast, LA largely abandoned predictive performance and shifted toward visually guided movements, allowing relatively accurate execution of the modified sequence at the cost of substantially slower responses and reduced reward efficiency.

Most strikingly, reinstatement of the original sequence rapidly restored predictive performance and long chunks, without obvious aftereffects. This recovery indicates that training on the modified sequence did not substantially overwrite the extensively practiced motor memory. Rather, the original routine remained intact and could be rapidly re-expressed when familiar sequence requirements were restored. Long-term retention, resistance to reorganization, and rapid reinstatement may therefore represent linked properties of a highly consolidated motor routine.

Several features of the extensively practiced sequence are consistent with habit-like motor control. Long predictive chunks became increasingly stable with practice, persisted after prolonged interruptions in training, and were resistant to reorganization when sequence requirements changed. For WI, familiar predictive responses persisted despite increased errors and reduced reward efficiency, consistent with the reduced sensitivity to behavioral outcomes characteristic of instrumental habits (Balleine and Dickinson, 1998; Yin and Knowlton, 2006; Smith and Graybiel, 2014). Although our task did not use a conventional outcome devaluation procedure, persistence when the familiar routine was no longer advantageous provides complementary evidence for habit-like control. Moreover, WI partially recovered rapid responses during the modified period without recovering stable long chunks, indicating that the motor routine, like habits, was not defined by speed alone. Together, predictive chunking, long-term retention, resistance to modification, persistence despite reduced reward efficiency, and rapid reinstatement of the original sequence provide converging evidence that extensive practice produced a strongly consolidated motor routine with prominent habit-like properties.

Previous studies in non-human primates have implicated distributed cortical and subcortical networks in sequence learning and execution. Neural activity in the supplementary motor area (SMA), pre-SMA, and premotor areas reflects various aspects of movement sequencing and representation (Tanji and Shima, 1994; Nakamura et al., 1998; Shima and Tanji, 2000; Tian et al., 2026). Inactivation studies have demonstrated the causal contributions of SMA, pre-SMA, and dorsal premotor cortex (PMd) to sequence acquisition and memory-guided sequence execution (Shima and Tanji, 1998; Nakamura et al., 1999; Ohbayashi et al., 2016; Ohbayashi, 2021). Hikosaka and colleagues proposed that motor sequence learning involves parallel neural systems operating in spatial and motor coordinates, with their relative contributions changing as learning progresses (Hikosaka et al., 1999, 2002). Consistent with this framework, distinct striatal regions contribute to different stages of sequence learning (Miyachi et al., 1997, 2002).

Extended practice is associated with differences in M1 neuronal activity between internally generated and visually guided reaching (Matsuzaka et al., 2007) and reduced M1 metabolic activity during extensively practiced sequences (Picard et al., 2013). Furthermore, inhibition of protein synthesis in M1 selectively impaired memory-guided sequence performance, with the magnitude of impairment decreasing with extended practice (Ohbayashi, 2020; Ohbayashi and Picard, 2026). Together, these findings suggest progressive stabilization of cortical processes supporting internally generated sequential movements.

Such stabilization may help explain the coexistence of long-term retention and behavioral inflexibility observed here. As a motor sequence becomes increasingly consolidated, the neural processes that support its efficient execution may also make the established pattern more resistant to reorganization. Cortical motor areas are likely to contribute to the long-term maintenance and expression of skilled sequential movements, whereas basal ganglia circuits have been implicated in action chunking, habit formation, and the selection of well-learned action sequences in rodent and non-human primates (Yin and Knowlton, 2006; Graybiel, 2008; Smith and Graybiel, 2014; Desrochers et al., 2015). The durable and inflexible motor routines observed in the present study may therefore emerge from interactions between cortical representations of highly practiced movements and corticostriatal mechanisms that favor the expression of established action sequences. Determining how these circuits change across extended practice, and how they respond when an established sequence must be reorganized, will require longitudinal neural recordings and causal manipulations.

Extensive repetition is a major factor promoting habit formation (Yin and Knowlton, 2006; Dolan and Dayan, 2013), and the prolonged training used here allowed us to follow the emergence of several behavioral features compatible with increasingly habitual motor control. Over approximately 200–300 sessions, response times approached a plateau, predictive responses became predominant, and long movement chunks spanning the sequence became increasingly stable. With further practice, this highly organized performance persisted across prolonged interruptions in training, resisted reorganization when sequence requirements changed, and was rapidly reinstated when the original sequence was restored. Together, these features suggest that extensive practice established a highly consolidated motor routine with prominent habit-like properties.

The durability of this routine also raises questions about how long-term motor memories are maintained after extensive consolidation. Our recent findings have shown the decreasing sensitivity of practiced sequences to M1 protein synthesis inhibition with increasing training duration (Ohbayashi and Picard, 2026), suggesting that the processes supporting sequence maintenance may evolve as training continues. In this context, the present behavioral findings provide a framework for investigating whether and when repeated practice shifts a motor memory from a state that remains susceptible to reconsolidation-related modification toward a more stable, post-consolidation state that is increasingly resistant to reorganization.

In conclusion, years of practice produced a motor routine characterized by stable predictive chunking, long-term retention, resistance to modification, persistence despite reduced reward efficiency, and rapid reinstatement. These converging features are compatible with the development of habit-like motor control and suggest that the same processes that stabilize skilled motor memories may ultimately constrain their capacity for reorganization.

## Acknowledgments

This material is based on work supported in part by the Office of Research and Development, Medical Research Service, Department of Veterans Affairs, US National Institutes of Health grants R01 NS24328 (P.L.S.), P30 NS076405 (P.L.S.), P01 NS044393 (P.L.S.) and R01 NS129551 (M.O.). The contents do not represent the views of the Department of Veterans Affairs or the United States Government. We are grateful to Mike Page for the development of computer programs and to Michele O’Malley, Kathleen McDonald and Aimee Wheeler for their expert technical assistance.

## Author Contributions

Designed research; Performed research; Analyzed data; Wrote the first draft of the paper: NP

Edited the paper; Wrote the paper: NP and MO

